# Endocytosis delivers cardiolipin to drive nuclear expansion

**DOI:** 10.64898/2026.12.02.770957

**Authors:** Sakti Ranjan Rout, Swapnil Sahoo, Himani Dey, Abdur Rahaman

**Author notes:** Equal first author (Sakti Ranjan Rout, Swapnil Sahoo).

## Abstract

Nuclear envelope relies on endoplasmic reticulum for the membrane lipids^1^. A vesicular route delivering lipid to the nuclear envelope remains unknown. Here, we discover a previously unrecognised pathway to deliver specific phospholipid from plasma membrane to the nuclear envelope essential for nuclear expansion. The phospholipid cardiolipin (CL) incorporated into plasma membrane is internalized by endocytosis and subsequently accumulates at the nuclear envelope. However, phosphatidylethanolamine, despite undergoing endocytic uptake, fails to localize to the nuclear envelope, demonstrating selective lipid sorting. CL undergoes rapid, late endosome-mediated accumulation at the nuclear envelope after incorporation at the plasma membrane. Inhibition of endocytosis or late endosome function by pharmacological agents as well as by genetic disruption of Rab7 function, markedly impairs nuclear expansion. Further, selective inhibition of plasma membrane CL synthesis blocks nuclear development, a defect that is substantially rescued by exogenous CL, establishing the plasma membrane as a physiologically important CL source for rapid nuclear expansion. Together, our findings establish a selective endocytic mechanism for phospholipid trafficking to the nuclear envelope, expanding the current paradigm of nuclear-directed endosomal transport beyond protein cargo, and provide a mechanistic framework for understanding how rapid lipid redistribution contributes to nuclear envelope remodeling during nuclear expansion.

## Introduction

Endocytosis is a fundamental cellular process that enables eukaryotic cells to sense and respond to their extracellular environment by internalizing receptors, ligands and other plasma membrane-associated cargo into early endosomes^2^. Internalized cargo is then sorted for three principal destinations: degradation in endo-lysosomes, recycling to the plasma membrane, or transport to the trans-Golgi network. These trafficking pathways not only dynamically regulate receptor signalling, cargo turnover and cellular homeostasis but also maintain organelle identity and membrane composition^2^.

Although most endocytosed cargo follows these canonical trafficking routes, increasing evidence indicates that a subset of internalized proteins is selectively directed to the nucleus through specialized endosomal transport pathways^3^. One well-characterized mechanism involves retrograde trafficking from the plasma membrane through the Golgi apparatus and endoplasmic reticulum before nuclear entry^3^. Multiple plasma membrane proteins, including epidermal growth factor receptor (EGFR), ErbB-2 (HER2), β-dystroglycan, and platelet-derived growth factor receptor β (PDGFRβ), have been shown to reach the nucleus through this Golgi–ER-dependent pathway, where disruption of retrograde transport prevents their nuclear accumulation^4–7^. These studies established that endocytosis can serve not only degradative and recycling functions but also direct selective cargo to the nucleus^3^.

A second, considerably faster pathway involves nuclear envelope-associated endosomes (NAEs), which bypass the canonical retrograde pathway^3,8^. In this pathway, early endosomes dock at the nuclear envelope and directly transfer their protein cargo into the nucleus within minutes of internalization^3,8^. This raises the question whether endocytosis can similarly mediate the targeted delivery of lipids from plasma membrane to the nuclear envelope.

Here, we identify an endocytic pathway that rapidly delivers a specific phospholipid cardiolipin from the plasma membrane to the nuclear envelope. We show that external incorporation of cardiolipin to the plasma membrane is internalized and accumulates at the nuclear envelope within minutes through a Rab7-positive late endosome-dependent pathway. Furthermore, we demonstrate that the plasma membrane pool of cardiolipin is required for rapid nuclear expansion, revealing an unexpected functional role for endocytosis in nuclear membrane remodelling. Our findings support the presence of an endosomal pathway that carries lipids from plasma membrane to the nuclear envelope to meet massive lipid demands during nuclear biogenesis.

## Results

### 1. Cardiolipin from the plasma membrane is targeted to the nuclear envelope

*Tetrahymena* contains cardiolipin (CL) at the nuclear envelope (NE) in addition to mitochondria^9^, and we have demonstrated that a single cardiolipin synthase, TtCLS, localizes to both compartments^10^. Interestingly, TtCLS was also detected at the plasma membrane (PM), suggesting that CL may be present at the PM as well^10^. To investigate whether PM-derived CL can contribute to the NE pool, we incorporated TopFluor-labelled CL into the PM and monitored its intracellular localization over a period of time. Towards this objective we have incubated the cells with labelled CL from 5 minutes to 15 minutes and subsequently assessed its cellular distribution. The externally supplied cardiolipin is incorporated in the plasma membrane and internalized by the cells within 5 minutes of incubation (Figure 1A). Surprisingly labelled cardiolipin also accumulated in the nuclear envelope as early as 14 min after incubation albeit in a very small fraction of cells (Figure 1A). However, by 17 min post-incubation almost all the cells showed CL enrichment in the nuclear envelope. These results suggest that externally supplied cardiolipin is incorporated into the plasma membrane and delivered rapidly to the nuclear envelope.

**Figure 1.**
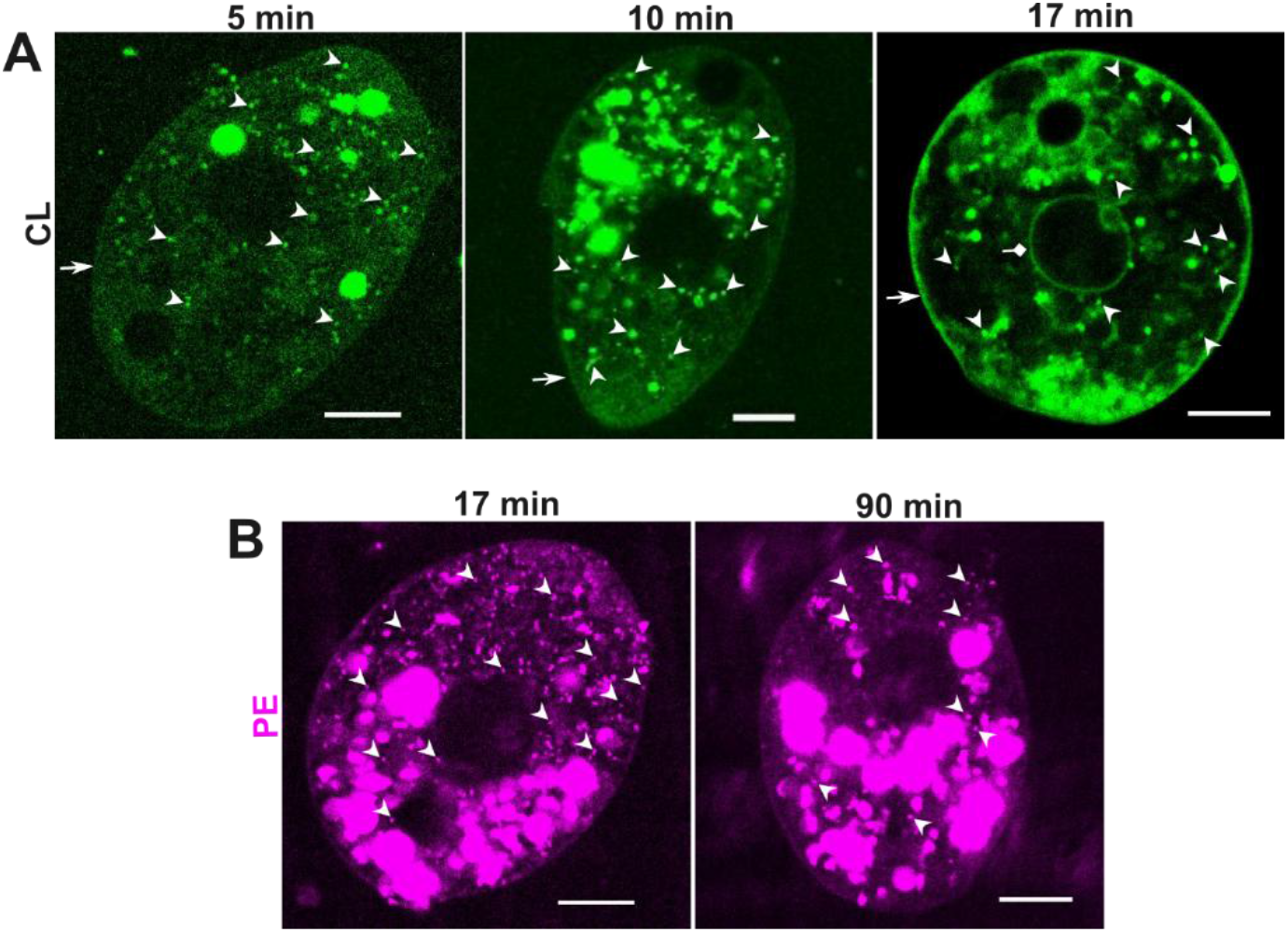
Cardiolipin is selectively delivered from the plasma membrane to the nuclear envelope. Confocal images of live Tetrahymena cells taken after incubation with liposomes containing either TopFluor-CL (A) or rhodamine-PE (B). The time of incubation with liposomes is indicated on the top. TopFluor-CL accumulates in the nuclear envelope after 17 min as indicated by diamond headed arrow. While the puncta containing either CL (green) or PE (magenta) are indicated by arrowhead, the plasma membrane is indicated by an arrow. Scale bars, 10 μm.

To determine whether this redistribution was a general property of exogenously supplied phospholipids, we performed parallel experiments using rhodamine-labelled phosphatidylethanolamine (rhodamine-PE). Although PE is an abundant phospholipid of both the PM and NE^9^, externally supplied rhodamine-PE failed to accumulate at the NE even after 90 min and despite being used at twice the concentration of TopFluor-CL (Figure 1B). These findings suggested that NE delivery is not simply a consequence of nonspecific lipid uptake rather selective and reveal a preferential pathway for the delivery of CL to the nuclear envelope.

### 2. Delivery of cardiolipin to the nuclear envelope depends on endocytosis

Because exogenous cargo is predominantly internalized through endocytosis, we first examined whether uptake of extracellular cardiolipin occurs through this pathway. We used FM4-64, a fluorescent dye widely used to monitor endocytic trafficking, and assessed its colocalization with externally supplied TopFluor-labelled CL. To minimize the effect of phagocytosis, another route by which external cargo is taken up in *Tetrahymena*, we have subjected the cells to starvation for 2h that inhibits phagocytosis by temporary retracement of oral apparatus^11^. TopFluor-CL was found to be colocalized strongly with FM4-64 within 5 min post-incubation suggesting its entry through endocytosis (Figure 2A). Since cardiolipin is accumulated in the nuclear envelope only after 14 minutes, these results suggest that externally supplied CL is first internalized into the cells before delivery to the nuclear envelope.

**Figure 2.**
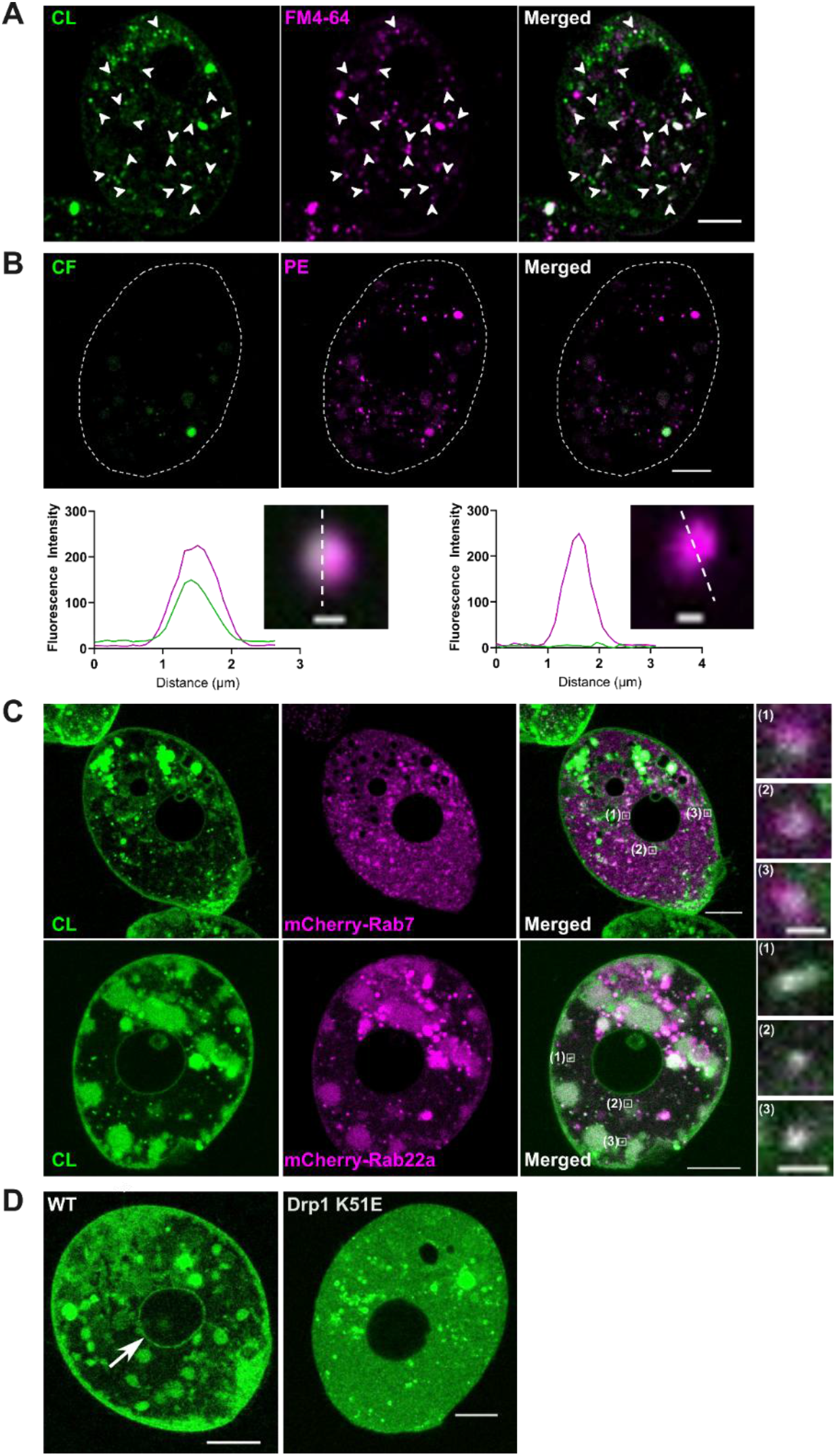
Cardiolipin is delivered to the nuclear envelope via endocytic pathway. A. Confocal image of a live Tetrahymena cell incubated with both TopFluor-CL liposomes and endocytic tracer FM4-64. Some of the FM4-64 positive puncta containing TopFluor-CL are indicated by arrow heads. Scale bar, 10 μm B. Confocal image of a live Tetrahymena cell incubated with Rhodamine-PE liposomes encapsulating carboxyfluorescein in the lumen (Upper panel). The liposome containing both rhodamine-PE and carboxyfluorescein is shown as a confocal image in the lower left panel along with the line profile. Similarly, the confocal image and line profile of the puncta inside the cell is shown on the right lower panel. The absence of green carboxyfluorescein signal in the rhodamine-PE containing puncta suggests fusion of liposome with plasma membrane before being internalised. Scale bar, 10 μm for upper panel and 0.5 μm for lower panel. C. Confocal images of live Tetrahymena cells expressing either mCherry-Rab7 (top) or mCherry-Rab22a (bottom) after incubation with TopFluor-labelled CL liposomes. Representative regions (1-3) containing Rab7 or Rab22a puncta co-localizing with CL are enlarged on the right. Scale bar, 10 μm except for enlarged puncta where the scale bar is 0.5 μm. D. Confocal images of either wild-type Tetrahymena cell (WT) or cell expressing Drp1-K51E after incubation with TopFluor-CL are shown. Arrow indicates accumulation of Topfluor-CL in the nuclear envelope. Expression of the Drp1 dominant negative allele inhibited cardiolipin enrichment in the nuclear envelope. Scale bar, 10 μm.

Externally supplied lipid in the form of liposomes can be internalized either after fusion of liposomes with the plasma membrane followed by endocytosis or liposomes can be endocytosed without being fused with the plasma membrane. To examine these possibilities, we have prepared the liposomes that simultaneously contain rhodamine-PE in the membrane and carboxy-fluorescein in the lumen. These liposomes also contain cardiolipin at the same proportion as used in the earlier experiments. We reasoned that if the liposomes are fused with plasma membrane then the carboxy-fluorescein in the lumen will be released into the cytosol and subsequent endocytosis of the labelled lipid from the PM will have rhodamine labelled endosomes but lacking luminal carboxy-fluorescein. As shown in figure 2B, almost all the rhodamine-PE labelled vesicles detected in the cytosol lack fluorescein signal, suggesting that the liposomes are fused with PM before it is internalized by endocytosis.

To further define the endosomal compartments associated with internalized CL, we expressed mCherry-tagged Rab22a or Rab7, markers of early or late endosomes, respectively^12^, and examined their colocalization with TopFluor-CL. Internalized CL was detected in both Rab22a-positive early endosomes and Rab7-positive late endosomes (Figure 2C), further supporting its trafficking through the endocytic pathway.

We next tested whether endocytosis is required for delivery of CL to the nuclear envelope (NE). Endocytosis was inhibited by expression of Drp1-K51E, the dominant-negative allele of the endocytic dynamin Drp1^13^ and the localization of exogenous TopFluor-CL was monitored over time (Figure 2D). In control cells, externally supplied CL accumulated in the NE within 17 min of addition. In contrast, in cells expressing Drp1-K51E, CL failed to accumulate at the NE even after 2 h. Thus, inhibition of endocytosis markedly impaired the delivery of exogenous CL to the NE, demonstrating that the endocytic pathway is required for this process. Taken together, these results demonstrated that externally supplied cardiolipin incorporates into the plasma membrane and enters the endocytic vesicles to finally reach nuclear membrane.

### 3. Delivery of cardiolipin from plasma membrane to the nuclear envelope depends on late endosome

The conventional retrograde pathway delivering cargo from plasma membrane to the nucleus is a slow process and takes several hours (4 to 6 h) in mammals^14,15^. Although the time required for conventional retrograde transport is not known in *Tetrahymena*, the rapid delivery of CL within 14 min indicates presence of an alternate route. To examine if a direct endocytic route involving early or late endosome is responsible for this process, we first evaluated the distribution of early and late endosomes relative to the nuclear envelope (Figure 3A). Early endosomes and late endosomes were marked using GFP-tagged Rab22a and Rab7, respectively, and the NE was visualized using ER-Tracker Red. We quantified Rab22a-positive and Rab7-positive puncta associated with the NE at the mid-plane of the nucleus and presented as bar graph in figure 3C. Notably, late endosomes were frequently associated with the NE, with ∼17 Rab7-positive puncta per nuclear mid-plane. In contrast, early endosomes were only occasionally detected at the NE, with only two Rab22a-positive puncta per nuclear mid-plane. We have confirmed if these endosomes also carry cardiolipin by using TopFluor-CL in the cells expressing either mCherry-Rab22a or mCherry-Rab7. Interestingly we observed TopFluor-CL in both early and late endosomes. However, majority of the TopFluor-CL containing endosomes that associate with nuclear envelope is Rab7 labelled late endosomes, with ∼19 Rab7-positive cardiolipin containing late endosomes as against ∼2.0 for Rab22a-positive early endosomes (Figure 3B and 3D). The preferential association of late endosomes with the NE and their association with TopFluor-CL suggest that they may deliver cardiolipin from plasma membrane to the nuclear envelope.

**Figure 3.**
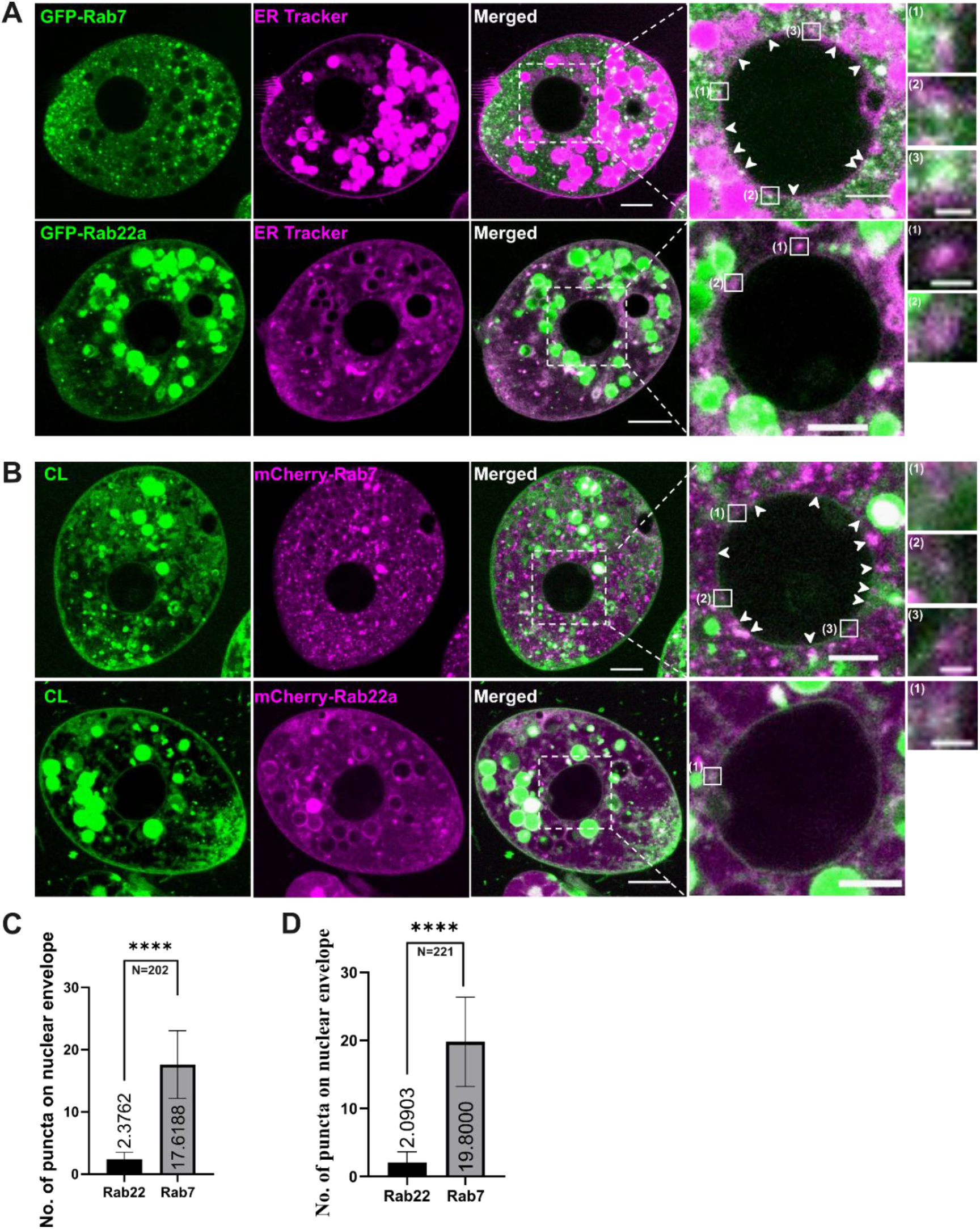
Late endosomes preferentially associate with the nuclear envelope. A. Confocal images of live cell expressing GFP-Rab7 or GFP-Rab22a and stained with ER-Tracker to visualize the nuclear envelope. Boxed regions around the nuclear envelope are enlarged in the adjacent panels. Insets 1–3 representative regions from GFP-Rab7-expressing cells and insets 1–2 representative regions from GFP-Rab22a-expressing cells are shown on the right. B. Same as in (A) except GFP tag was replaced with mCherry in both Rab7 and Rab22a, and TopFluor-CL liposomes were used in place of ER-Tracker Red. Scale bar, 10 μm; enlarged nuclear-envelope region scale bar, 5 μm; scale bar for numbered boxed region, 1 μm. C. Quantification of Rab22a and Rab7-positive endosomal puncta associated with the nuclear envelope for indicated condition as shown in A. n= 202 cells from three independent experiments. D. Quantification of CL-positive endosomal puncta associated with the nuclear envelope in Rab22a- and Rab7-expressing cells for indicated condition as shown in B. n= 221 cells from three independent experiments. The P value for both panel C and D is <0.0001

To directly test whether late endosomes are required for CL delivery to the NE, we blocked endosomal maturation by expressing the dominant-negative Rab7 allele, Rab7-T23N, which impairs the transition of early endosomes to late endosomes. Either wild-type cells or cells expressing Rab7-T23N were incubated with TopFluor-CL-containing liposomes, and CL localization was monitored over a period of time (Figure 4A). In wild-type cells, TopFluor-CL enriched the NE within 17 min of incubation. In contrast, we did not observe this enrichment of TopFluor-CL at the NE of Rab7-T23N expressing cells even after 40 min. Thus, inhibition of late endosome maturation strongly impaired the delivery of CL from the PM to the NE. This result suggests presence of a late endosome mediated endocytic route to deliver cardiolipin to the nuclear envelope.

**Figure 4.**
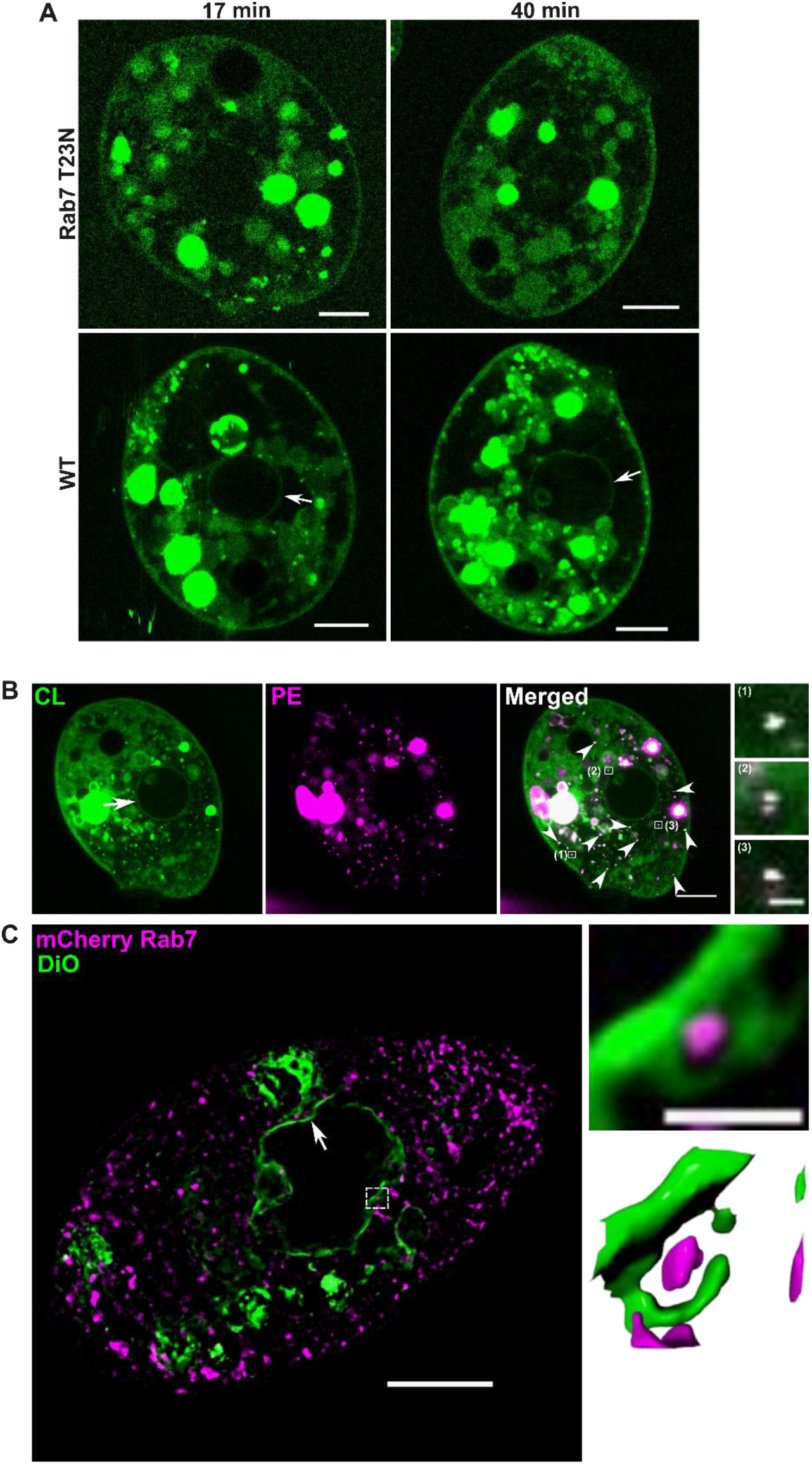
Late endosome mediates cardiolipin delivery to the nuclear envelope without membrane fusion. A. Representative confocal images of Tetrahymena cells captured over a period of 40 min after incubation with TopFluor-CL. While the enrichment of CL signal is clearly detectable within 17 min of incubation in the nuclear envelope (arrow) of the wild-type cell (WT), the enrichment is inhibited in the cells expressing Rab7-T23N and was not visible even after 40 min. Scale bar, 10 μm B. Confocal image of a live Tetrahymena cell taken after incubation with liposomes containing both TopFluor-CL and rhodamine-PE. Some puncta containing both CL and PE are also indicated by arrow heads in the merged image. Three puncta are enlarged and shown on the right side of the merged image to visualize both the labelled lipids. Scale bars, 10 μm. Scale bar in the enlarged numbered box is 1 μm. C. A representative Tetrahymena cell expressing mCherry-Rab7, stained with DiO post fixation imaged in a super-resolution structured illumination (SIM^2^) microscope. The left panel shows the merged image with Rab7-positive late endosomes (magenta) and the DiO-stain in green. The nuclear envelope is indicated by an arrow. A portion of boxed region is enlarged (top right) to visualize a late endosome wrapped around by nuclear envelope invagination. A three dimensional reconstructed image is also presented at the bottom right to show absence of any direct contact between late endosome and nuclear envelope. Scale bar, 10 μm. Scale bar in the enlarged box, 1 μm.

Delivery of cardiolipin from late endosome to the nuclear envelope raises the question whether the transfer is mediated by direct fusion between them. To evaluate this, we incorporated both TopFluor-CL and rhodamine-PE into the same liposomes, and simultaneously followed their intracellular trafficking. Both Rhodamine-PE and TopFluor-CL entered the same vesicles, many of which reached nuclear envelope. However, specific accumulation of TopFluor-CL but not rhodamine-PE in the nuclear envelope (Figure 4B) excludes the possibility of gross membrane fusion. This result indicates presence of an alternate mechanism to incorporate cardiolipin to the nuclear envelope. In such a scenario, we expect to see late endosome in the close vicinity of nuclear envelope without forming any direct membrane contact. We indeed observe mCherry-Rab7 labelled late endosome wrapped around by the protruding nuclear envelope without apparent membrane fusion, as assessed by super-resolution microscopy (Figure 4C). These results support our conclusion that late endosome transfers cardiolipin to the nuclear envelope independent of membrane fusion.

Together, these observations demonstrate that late endosomes are critical for the endocytic transport of CL from the plasma membrane to the nuclear envelope, identifying a direct late endosome-dependent vesicular route for phospholipid delivery to the nuclear envelope.

### 4. Cardiolipin delivery by late endosomes is important for nuclear expansion

*Tetrahymen*a micronuclei undergo several-fold (10 to 15 fold) expansion in volume during conjugation to form new macronuclei (MAC), and cardiolipin plays an important role in this process^16^. We therefore hypothesized that the delivery of PM-derived CL to the nuclear envelope through late endosomes may contribute to the rapid nuclear expansion associated with MAC development. Accordingly, inhibition of endocytic trafficking, and specifically late endosome function would be expected to impair MAC development.

We first examined whether inhibition of endocytosis affects MAC development using dynasore, an inhibitor of the GTPase activity of dynamin and dynamin-related proteins^17^. Treatment of conjugating cells with dynasore significantly reduced the fraction of cells undergoing new MAC development, from approximately 95% in control cells to 60% following treatment (Figure 5A), indicating that endocytic trafficking is important for MAC development. Consistent with this finding, inhibition of endosomal function with chloroquine also markedly impaired MAC development (Figure 5A). We next used bafilomycin A1, which more specifically disrupts late endosomal function and maturation^18^, to assess the contribution of late endosomes. Bafilomycin A1 treatment caused a pronounced reduction in MAC development, with fewer than 40% of treated cells developing a new MAC compared with more than 90% of untreated control cells (Figure 5A). These findings suggest that functional late endosomes are required for efficient nuclear expansion during MAC development.

**Figure 5.**
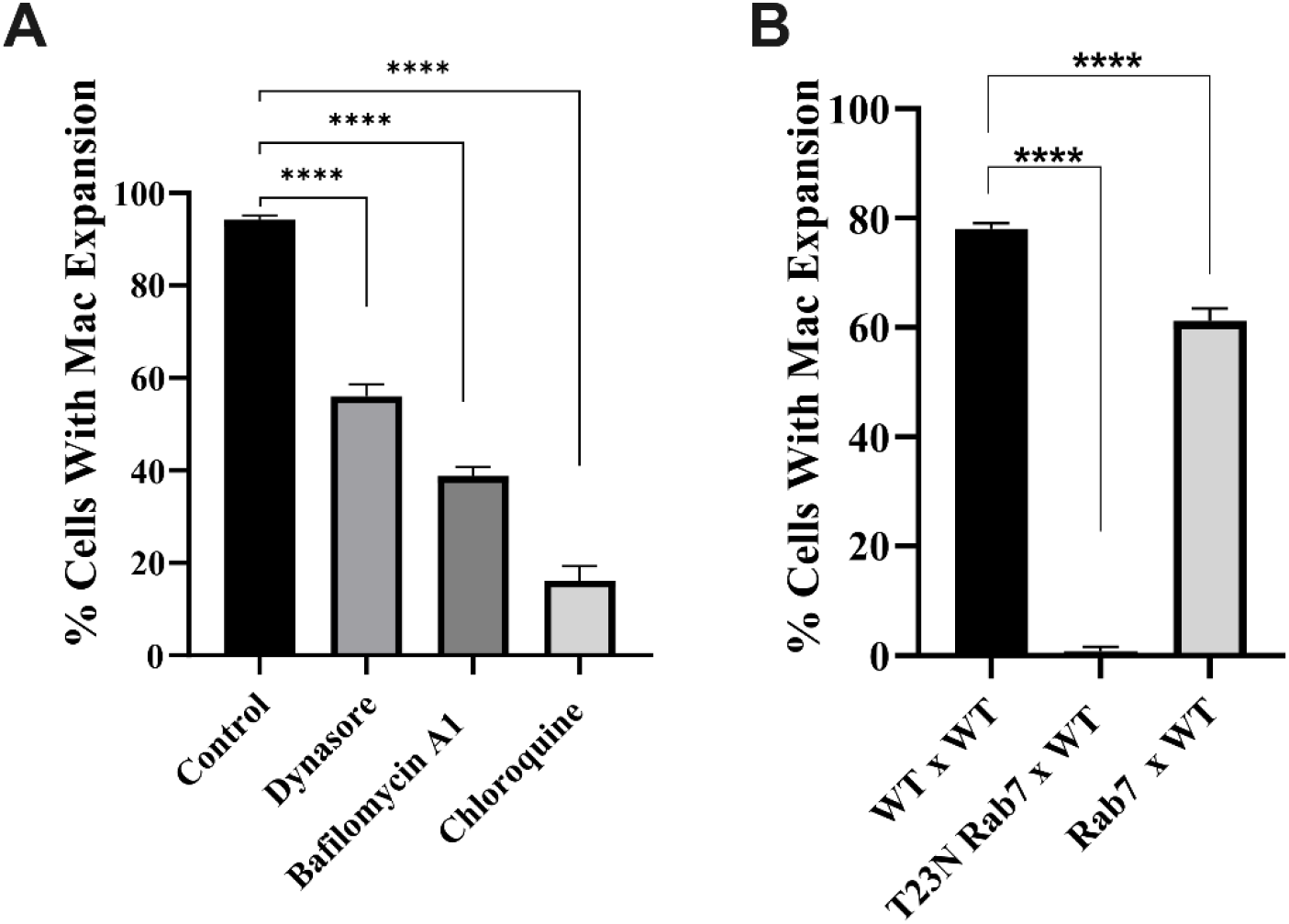
Inhibition of endocytosis and late endosome maturation inhibit macronuclear expansion. A. Graph showing percent conjugating cell pairs with new MACs, treated with different pharmacological agents namely dynasore, bafilomycin A1 and chloroquine. The cells without any treatment was used as control. The MAC development was assessed after 8hrs of conjugation. B. Quantification of percentage of MAC development in various conjugating pairs. WT × WT= Conjugating pairs with both the partners as wild-type cells; T23N Rab7 × WT= conjugating pairs of wild-type Tetrahymena cells with the cells expressing Rab7-T23N dominant negative allele; Rab7 × WT= conjugating pairs of wild-type Tetrahymena cells with the cells expressing wild-type Rab7 allele. Statistical analysis was performed using paired t-test. n=500 conjugating pairs. P< 0.0001.

To more specifically determine the requirement of late endosomes for MAC development, we expressed the GTP hydrolysis-defective dominant-negative allele Rab7-T23N in one of the conjugating partners. We analyzed MAC development in multiple combinations of conjugating pairs (Figure 5B). As expected, ∼ 80% of cells in the wild-type × wild-type cross developed new MACs. Although expression of wild type Rab7 in one of the partners reduced MAC development from 80% to 60%, inhibition was drastic (MAC development less than 10%) when one conjugating partner expressed Rab7-T23N (Figure 5B). This result suggests that functional late endosome is important for MAC development.

Together, these results demonstrate that endocytic trafficking, and in particular Rab7-dependent late endosome function, is essential for efficient MAC development. Given that late endosomes mediate the delivery of CL from PM to the NE, these findings support a model in which late endosome-dependent CL trafficking contributes to the rapid nuclear expansion accompanying new MAC development.

### 5. Plasma-membrane pool of cardiolipin is required for rapid nuclear expansion

Although our results demonstrate that late endosomes specifically transport cardiolipin from the plasma membrane) to the nuclear envelope and that late endosome function is required for efficient macronuclear development, it remained unclear whether the defect in MAC development caused by late endosome inhibition results directly from impaired CL delivery. To address this question, we first assessed if externally supplied cardiolipin can also accumulate in the nuclear envelope during MAC development stage of conjugation. The TopFluor-CL, when added to the conjugating cells just prior to MAC development stage, can reach nuclear envelope including that of newly formed MAC anlagen (Figure 6A). This result confirms the presence of a similar mechanism for cardiolipin delivery from the PM to the NE in conjugating cells. Since phagocytosis is completely inhibited in the conjugating cells^19^, this result further confirms the delivery of cardiolipin from plasma membrane to the nuclear envelop by endocytic route rather than by phagocytosis.

**Figure 6.**
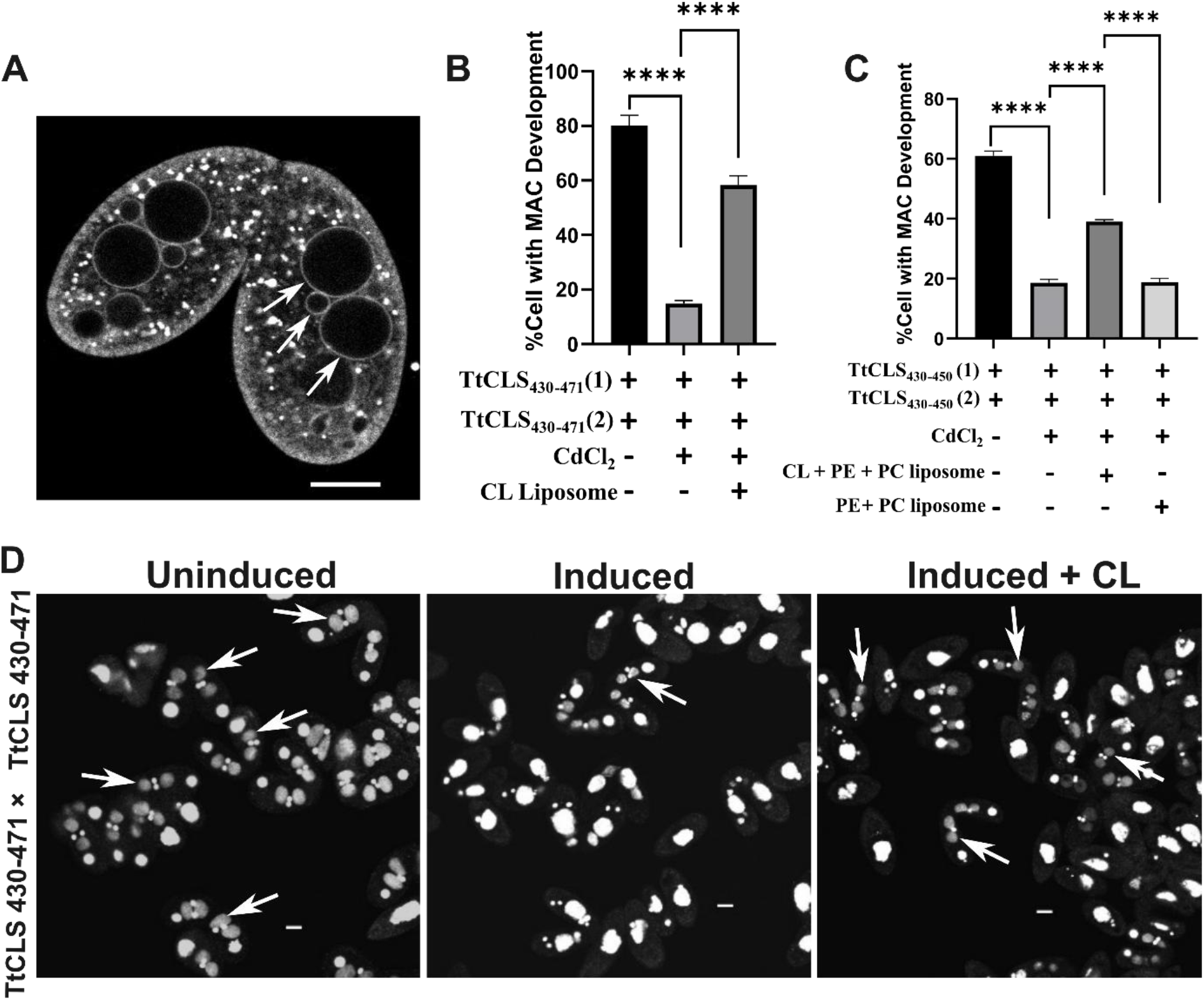
Macronuclear expansion depends on plasma membrane pool of cardiolipin. A. Confocal image of a conjugating Tetrahymena pair after incubation with TopFluor-CL liposomes. The TopFluor-CL enrichment in the nuclear envelope is indicated by arrows. B and C. The quantification of MAC development of Tetrahymena conjugating pairs transformed either with TtCLS430-471 (panel B) or with TtCs430-450 (panel C) at 8 h post-conjugation. Transgene expression was induced by addition of CdCl2. The experiments were performed either in presence or absence of liposomes containing PC, PE and CL. The liposome containing PC and PE were used as a control. Statistical analysis was performed using paired t-test. n=700 conjugating pairs. P< 0.0001. D. Representative confocal images of DAPI-stained Tetrahymena conjugating cells transformed with TtCLS430-471 at 8h post conjugation. Image of the conjugating pairs before (left panel) or after (middle panel) induction with CdCl2. The right panel represents the conjugating pairs as in the middle but additionally supplemented with CL-containing liposomes. Some of the pairs with MAC development are indicated by arrow. Scale bar, 10 μm.

After demonstrating the delivery of cardiolipin from PM to NE in the conjugating cells, we next evaluated the role of plasma-membrane pool of cardiolipin in MAC development. We specifically perturbed CL synthesis at the PM by expressing a fragment of *Tetrahymena thermophila* cardiolipin synthase (TtCLS; amino acids 430–471) that localizes to the PM. Because this fragment lacks the catalytic domain of TtCLS, we reasoned that its expression would selectively interfere with CL synthesis at the PM. Transformants of two different mating types were crossed in the presence or absence of cadmium chloride, which induces expression of TtCLS_430–471_, and MAC development was quantified (Figure 6B). In the absence of cadmium chloride, approximately 80% of conjugating pairs developed new MAC. In contrast, induction of TtCLS_430–471_ expression resulted in a pronounced reduction in MAC development, with fewer than 20% of conjugating pairs developing a new MAC (Figure 6B). These results indicate that CL synthesis at the PM is required for efficient MAC development.

One potential concern was that expression of TtCLS_430–471_ might indirectly perturb CL synthesis in other cellular compartments, including the mitochondria and nuclear envelope, rather than selectively affecting the PM pool. To distinguish between these possibilities, we externally supplied CL to the PM of conjugating pairs expressing TtCLS_430–471_ by incubating the cells with CL-containing liposomes and assessed MAC development. Exogenous CL substantially rescued the MAC development defect, restoring MAC formation to approximately 60% compared with less than 20% in cells expressing TtCLS_430–471_ without CL supplementation (Figure 6B and 6D). The similar results showing inhibition of MAC development and rescue with CL supplementation were also obtained using another smaller fragment with only 21 amino acid residues (TtCLS_430-450_) that exclusively localises to the plasma-membrane (Figure 6C). The MAC development defect caused by TtCLS_430–450_ expression is also associated with depletion of the PM pool of CL, since external incorporation of cardiolipin into the plasma membrane is able to rescue the defect. To further establish that the rescue is specifically by external incorporation of CL, we performed parallel experiments using liposomes containing PC (phosphatidylcholine) and PE, the two additional lipids present in the CL-containing liposomes. The liposomes lacking CL failed to rescue MAC development (Figure 6C). Thus, restoration of the phenotype specifically by exogenous CL confirms that the PM pool of CL is required for efficient MAC development.

Together, our results support a model in which, plasma membrane pool of cardiolipin is internalised by endocytosis, carried by late endosome and finally delivered to the nuclear envelope without membrane fusion (Figure S1). Overall, our results identify a previously unrecognized endocytic route to supply phospholipid from plasma membrane to the nuclear envelope to support rapid nuclear expansion.

## Discussion

Endocytosis has long been recognized as a major mechanism for internalizing extracellular molecules and plasma membrane components, its established functions have largely been confined to receptor signalling, membrane recycling, lysosomal degradation and retrograde trafficking^2^. In contrast, our findings reveal an unexpected role for endocytosis in targeted phospholipid delivery to the nuclear envelope. Importantly, this transport is highly selective, as externally incorporated phosphatidylethanolamine, despite being abundant in both the plasma membrane and nuclear envelope, failed to accumulate at the nuclear envelope under identical conditions. The delivery of cardiolipin therefore argues against passive membrane flow and instead suggests the existence of a dedicated sorting mechanism that recognizes cardiolipin during transfer to the nuclear envelope.

Several independent lines of evidence presented in this study establish that cardiolipin reaches the nuclear envelope through an endocytic pathway. Internalized cardiolipin associates with endocytic vesicles including early endosomes and late endosomes, and inhibition of endocytosis abolishes cardiolipin accumulation at the nuclear envelope. Therefore, it can be concluded that plasma membrane-derived cardiolipin is actively internalized through the endocytic pathway before reaching the nuclear envelope, rather than diffusing through intracellular membranes. In addition to endocytosis, *Tetrahymena* cells also uptake external cargos via phagocytosis and Drp1-K51E inhibits this process. Since phagocytosis is completely inhibited in the conjugating *Tetrahymena*^19^, accumulation of externally supplied cardiolipin in the nuclear envelope during conjugation strengthens our conclusion that the endocytic pathway rather than phagocytosis is involved in this delivery.

An important finding of this study is that cardiolipin delivery to the nuclear envelope can occur independently of the classical Golgi-dependent retrograde transport pathway. Retrograde trafficking through endosomes, the Golgi apparatus and the endoplasmic reticulum represents the best-characterized route by which plasma membrane-derived cargos such as (EGFR), ErbB-2 (HER2), β-dystroglycan, and platelet-derived growth factor receptor β (PDGFRβ) reaches intracellular compartments, including the nucleus^3–6^. However, specific lipid delivery to the nuclear envelope via conventional retrograde trafficking is not known. Although time required for conventional retrograde transport involving Golgi and ER in *Tetrahymena* is not known and a direct evidence excluding the involvement of retrograde trafficking is lacking, the nuclear accumulation of cardiolipin within 14 minutes of incubation strongly supports presence of an alternate route. The retrograde trafficking is generally a slow process and requires more than four hours to deliver cargo to the nucleus in mammals^14,15^. Moreover, conventional retrograde transport involves Golgi and ER. The absence of any detectable CL in the ER network structure more importantly in the peri-nuclear region argues against major involvement of this pathway for cardiolipin delivery to the nuclear envelope. Additionally, internalized cardiolipin was detected in both early and late endosomes, and late endosomes displayed a strong association with the nuclear envelope, suggesting functional specialization during nuclear-directed trafficking. Consistent with this interpretation, inhibition of endosome maturation by expression of dominant-negative Rab7 inhibited cardiolipin accumulation at the nuclear envelope, indicating that progression through the late endosomal compartment is required for efficient transport. A strong association of Rab7-positive late endosomes with nuclear envelope and accumulation of cardiolipin in the late endosomes including those in the vicinity of and associated with the nuclear envelope further support direct delivery from late endosome to the nuclear envelope rather than involvement of conventional retrograde transport. While the present data do not directly visualize lipid transfer from late endosomes to the nuclear envelope, they strongly support a model in which Rab7-positive late endosomes serve as critical intermediates for cardiolipin delivery. Interestingly, this delivery is selective since PE, although associates with the same late endosomes as cardiolipin, failed to accumulate in the nuclear envelope. The absence of PE accumulation at the nuclear envelope argues against simple late-endosome fusion with the nuclear envelope, which would be expected to deliver both lipids. This interpretation is further supported by our observation that late endosomes reside within nuclear envelope invaginations without apparent membrane fusion (Figure 4C). These findings expand the current understanding of intracellular membrane trafficking by identifying an alternative pathway through which specific membrane lipids can be delivered to the nucleus, supporting a model of selective delivery of cardiolipin rather than bulk membrane fusion.

The functional significance of cardiolipin delivery from the plasma membrane to the nuclear envelope is demonstrated by its essential role during macronuclear development in *Tetrahymena*. Formation of the new macronucleus requires rapid and extensive nuclear membrane expansion, a process previously shown to depend on cardiolipin^16^. Here, inhibition of endocytosis, disruption of endosomal function and specific inhibition of late endosome maturation all resulted in a marked reduction in macronuclear development, establishing that endocytic trafficking is indispensable for efficient nuclear expansion. Since Rab7 inhibition simultaneously blocks cardiolipin delivery to the nuclear envelope and impairs macronuclear development, these observations strongly support a mechanistic link between late endosome-mediated cardiolipin transport and nuclear membrane biogenesis during differentiation. Rather than serving solely as degradative compartments, late endosomes therefore appear to provide an efficient intracellular route for supplying membrane lipids during periods of exceptionally high membrane demand.

Our study further demonstrates that the plasma membrane constitutes a physiologically important source of cardiolipin required for rapid nuclear expansion. Selective inhibition of plasma membrane-associated cardiolipin synthesis by expression of the plasma membrane-localized fragment of cardiolipin synthase (TtCLS_430–450_ or TtCLS_430-471_) markedly impaired macronuclear development (Figure 6). Importantly, this defect was substantially rescued by exogenous cardiolipin, whereas liposomes lacking cardiolipin failed to restore nuclear development, demonstrating that rescue is specific to cardiolipin rather than resulting from nonspecific membrane supplementation. Together, the study demonstrates that plasma membrane-derived cardiolipin contributes directly to nuclear membrane biogenesis.

Though a vesicular route to nuclear envelope exists, it is known to deliver non-lipid cargoes involving retrograde transport^3^. Moreover, a direct vesicular route to the nucleus involving early endosome is shown to deliver Pseudomonas endotoxin, a non-cellular cargo^8^. However, a vesicular route carrying lipid from plasma membrane to nuclear envelope was not known before this study. Therefore, the present study provides a new mechanism explaining direct delivery of specific phospholipid from plasma membrane to the nuclear envelope using a novel endocytic vesicular pathway. In an early eukaryote like *Tetrahymena*, a vesicular route seems to be adapted for the delivery of plasma membrane derived lipid directly to the nuclear envelope to meet rapid nuclear expansion. Interestingly, vesicles can support both formation of new nuclear membrane as well as its expansion in higher eukaryotes including mammals^20^. Further studies demonstrating presence of a direct vesicular route *in vivo* that carries phospholipid from plasma membrane to nuclear envelope in other eukaryotic organisms will strengthen the model of origin of nuclear membrane biogenesis.

Collectively, our findings establish a new paradigm for intracellular lipid trafficking in which endocytosis functions not only in membrane internalization and cargo degradation but also in selective phospholipid transport to the nuclear envelope. It reveals a previously unrecognized role for late endosomes in maintaining nuclear membrane lipid homeostasis. Given the fundamental importance of nuclear membrane remodeling during cell growth, differentiation, and development, analogous endocytic lipid transport pathways may operate in other eukaryotic systems.

## Materials and Method

### 1. *Tetrahymena* Strains and Culture Conditions

Wild-type *Tetrahymena thermophila* strains CU428.1 and B2086.1 were obtained from the *Tetrahymena* Stock Center, Cornell University, USA. Cells were grown in SPP medium containing 2% (w/v) proteose peptone, 0.2% (w/v) yeast extract, 0.1% (w/v) glucose, and 0.003% (w/v) Fe-EDTA at 30°C with shaking at 90 rpm. For conjugation, cells were grown to approximately 5 × 10⁵ cells/mL and starved separately in DMC medium (0.17 mM sodium citrate, 0.1 mM NaH₂PO₄, 0.1 mM Na₂HPO₄, 0.65 mM CaCl₂, and 0.1 mM MgCl₂) for 16–20 h at 30°C. Conjugation was initiated by mixing equal volumes of the two mating types and incubating at 30°C without shaking. For short-term maintenance, cultures were kept at room temperature. For long-term preservation, wild-type or transformed cells were starved in DMC and 8% DMSO (v/v) was added to the cells before storing in liquid nitrogen.

### 2. *Tetrahymena* Transformation

*Tetrahymena thermophila* cells were transformed by electroporation or biolistic particle bombardment, as appropriate for the construct. For electroporation, conjugating cells were harvested during macronuclear development, washed with 10 mM HEPES (pH 7.5), and electroporated with 18–22 μg plasmid DNA in a 2-mm cuvette at 250 V, 275 μF, and 13 Ω. For biolistic transformation, gold microcarriers (1 μm) were coated with DNA using CaCl₂ and spermidine, washed with 70% ethanol and resuspended in 100% ethanol before spreading onto macrocarrier disks. Starved cells were resuspended in DMC and spread onto DMC-soaked Whatman filter paper. DNA-coated microcarriers were delivered using PDS-1000/He particle bombardment system. The transformed cells were recovered in SPP medium and incubated at 25°C overnight before selection with the appropriate antibiotic (paromomycin or blasticidin S).

### 3. Liposome preparation and incubation with *Tetrahymena* cells

Liposomes were prepared from lipid stocks in chloroform at a total lipid concentration of 250 μg/mL. We used either TopFluor-CL 5% (Avanti Polar Lipids, Cat#: 810286C) and PC 95% (Avanti Polar Lipids, Cat#: 840051) for TopFluor-CL liposomes or rhodamine-PE 5% (Avanti Polar Lipids, Cat#: 810150P) and PC 95% for rhodamine-PE-liposomes. For dual labelled liposomes, TopFluor-CL 5%, rhodamine-PE 5, and PC 90% for PE/CL liposomes. Lipid mixtures were dried under nitrogen to form a thin film and further vacuum-dried for 2–3 h. The lipid films were hydrated with DMC and subjected to 15–20 freeze–thaw cycles by alternately immersing the samples in liquid nitrogen and incubating at 37°C.

For rescue experiments, liposomes containing CL 10%, PE 20% (Avanti Polar Lipids, Cat#: 840021), and PC 70% or PE 30% and PC 70% were prepared using the same procedure.

For encapsulating carboxyfluorescin, mixture of PC 90%, CL 5% (Avanti Polar Lipids, Cat#: 840012), rhodamine-PE 5% were dried and the lipid film was hydrated with 25 mM carboxyfluorescin (Thermo Fisher Scientific, Cat# C194) in DMC.

*Tetrahymena* cells (1 x 10^5^ cells/ml) were incubated with fluorescently labelled liposomes (15 μl/ml) for 5, 10 or 15 min and washed twice before imaging. For time kinetics, the *Tetrahymena* cells were imaged immediately after addition of TopFluor-CL liposomes without washing. Multiple random fields were selected and imaged upto 40 min post-incubation

For conjugating cells, TopFluor-CL liposomes were added at 7h 45 min post-conjugation and imaged after 8h post-conjugation.

### 4. Confocal Microscopy

Either live or the fixed *Tetrahymena* cells were imaged in Leica DMI8 confocal laser-scanning microscope. Fixation was performed by incubating the cells with 4% paraformaldehyde in 50 mM HEPES, pH 7.5 for 20 min at room temperature, stained with 0.25 μg/mL DAPI (Invitrogen, USA) and washed with 10 mM HEPES, pH 7.5 before imaging.

### 5. FM4-64 Staining

*Tetrahymena* cells (<1 × 10⁵ cells/mL) were starved for 2 h before incubating with 5 μM FM4-64 (Invitrogen, USA, Cat#: T13320), and TopFluor-CL liposomes. The cells were washed after 3 min of incubation and imaged using a confocal microscope.

### 6. Expression of Drp1-K51E, Rab7, and Rab22a and cardiolipin delivery assay

The Drp1-K51E-pVGF, GFP-Rab7-pIGF, GFP-Rab22a-pIGF, Rab7-mCherry-2HA-ncvB, and Rab22a-mCherry-2HA-ncvB constructs were obtained from Prof. Aaron Turkewitz’s laboratory (University of Chicago, USA). *Tetrahymena* cells were transformed by electroporation or biolistic bombardment, and selected with paromomycin sulfate (100 μg/mL) except for cells transformed with Rab7-mCherry-2HA-ncvB which were selected using blasticidin S (60 μg/mL) in presence of 1 μg/mL CdCl_2_. Transgene expression was induced with 1 μg/mL CdCl₂ for 2.5h except for Drp1-K51E which was induced for 3.0h when the cell density reached around 1 × 10⁵ cells/mL. TopFluor-labeled CL liposomes were added during the final 15 min of induction, washed the cells and analyzed by confocal microscopy.

### 7. Assessment of nuclear envelope associated endosomes

GFP-Rab7- or GFP-Rab22a-expressing *Tetrahymena* cells were incubated with 0.5 μM ER-Tracker Red (Invitrogen, USA, Cat#: E34250) 1.5 h post induction. After another 1 h, cells were washed twice with SPP medium and imaged in a confocal microscope. Rab7- or Rab22a-positive puncta associated with the mid plane of the nuclear envelope were quantified and the data were analysed using GraphPad Prism 8. Similarly, cells expressing mCherry tagged Rabs were incubated with TopFluor-CL.

### 8. Super-resolution structured illumination (SR-SIM^2^) microscopy

*Tetrahymena* cells expressing Rab7-mCherry were fixed with 4% paraformaldehyde in 50 mM HEPES, pH 7.5, stained with 5 μg/mL DiO(3) for 10 min, washed three times and imaged using a Zeiss Elyra 7 SIM^2^ microscope equipped with a Plan-Apochromat 63×/1.4 NA oil-immersion objective and an sCMOS camera. 3D reconstruction was performed using Zeiss Zen Blue software.

### 9. Pharmacological Drug Treatment

Conjugating *Tetrahymena* cells were treated either with 100 μM dynasore (Sigma-Aldrich, USA, Cat#: 324410) 7 h post-conjugation or with 400 nM bafilomycin A1 (Sigma-Aldrich, USA, Cat#: B1793) 5 h post-conjugation or with 1 mM chloroquine (Sigma-Aldrich, USA, Cat#: C6628) 6 hr post-conjugation. Macronuclear (MAC) development was assessed at 8 h post-conjugation after DAPI staining of the fixed cells. The percent macronuclear development was quantified and the data were analysed using GraphPad Prism 8.

### 10. Generation of Dominant-Negative Rab7 Mutant

*Tetrahymena* Rab7 sequence was aligned with mammalian Rab7 to identify the residue important GTP hydrolysis. The threonine residues at position 23 was mutated to generate GTP hydrolysis defective mutant of *Tetrahymena* Rab7. For this purpose, the Rab7 open reading frame was first PCR amplified from *Tetrahymena* genomic DNA using forward primer (5′-CACCCTCGAGATGAGCACAAATAAAAGAAAGC-3′) and reverse primer (5′-GCGGGCCCTCAACAAGGGCAG-3′). An additional four nucleotides (CACC) followed by XhoI restriction site for the forward primer and an ApaI site for the reverse primer at the 5’ end were introduced. The amplified product was cloned into pCR2.1-TOPO vector using TOPO cloning Kit (Invitrogen, USA). The T23N mutation was introduced by site-directed mutagenesis using the forward primer (5′-CATTTTTATTAAAATAAATAGTGTAGGAAAGAATTCTCTTATGAACCAGTAAAATGTTTTTACAG-3′) and reverse primer (5′-CTGTAAAAACATTTTACTGGTTCATAAGAGAATTCTTTCCTACACTATTTATTTTAATAAAAATG-3′). The mutant clone was confirmed by sequencing and subcloned into modified pVGF expression vector (GFP replaced with mCherry) using XhoI and ApaI restriction sites. The resulting mCherry-Rab7-T23N-pVGF construct was introduced into *T. thermophila* cells by electroporation, and transformants were selected with paromomycin sulphate (100 μg/ml). Transgene expression was induced with CdCl₂ (1–2 μg/mL) for 3 h before addition of liposomes.

### 11. Inhibition of MAC Development by TtCLS Fragments and Rescue with CL Liposomes

*Tetrahymena* cardiolipin synthase fragments comprising amino acids 430–471 (TtCLS_430–471_) or 430–450 (TtCLS_430–450_), which localize to the plasma membrane (Sahoo *et al*.,)^10^ were transformed into *Tetrahymena* cells by electroporation as mentioned earlier. Positive transformants were selected using paromomycin sulphate. Transformants of two different mating types expressing either of the fragments were grown separately, starved in presence of 0.05 μg/mL CdCl₂ for 16h. Conjugation was initiated by mixing both the mating types, followed by addition of 0.15 μg/mL (final concentration 0.2 μg/mL) CdCl₂ at 4 h post-conjugation. At 6 h post-conjugation, either CL liposomes or PE liposomes (final concentration 4.0 μg/mL) were added to the medium. Eight-hour post-conjugation, the cells were fixed and stained with DAPI (0.5 μg/mL) before imaging with a confocal microscope. The percentage pairs developing new MAC were measured and analysed using GraphPad Prism 8.

## Acknowledgements

We thank Prof. Aaron Turkewitz from University of Chicago for critical evaluation and valuable comments on the manuscript. We also thank Ms. Gargi Dey and Ms. Urbi Ghosh of the AR laboratory for their help and support throughout this study.

## Conflict of Interest

The authors declare that they have no conflict of interest.

## Data Availability declaration

Authors confirm that all relevant data are included in the paper and/ or its supplementary information files. The constructs, reagents, and cell lines can be provided by the National Institute of Science Education and Research. Requests for the constructs and reagents should be submitted to A.R. at.

## Author Contributions

A.R. originally conceived the rationale for this project, planned the experimental direction, interpreted data and wrote the manuscript. S.R.R. and S.S. conducted experiments, wrote the manuscript and compiled the figures. H.D. performed some of the initial experiments. S.R.R. and S.S. contributed equally to the manuscript.

## Supplementary Information

**Figure S1.**
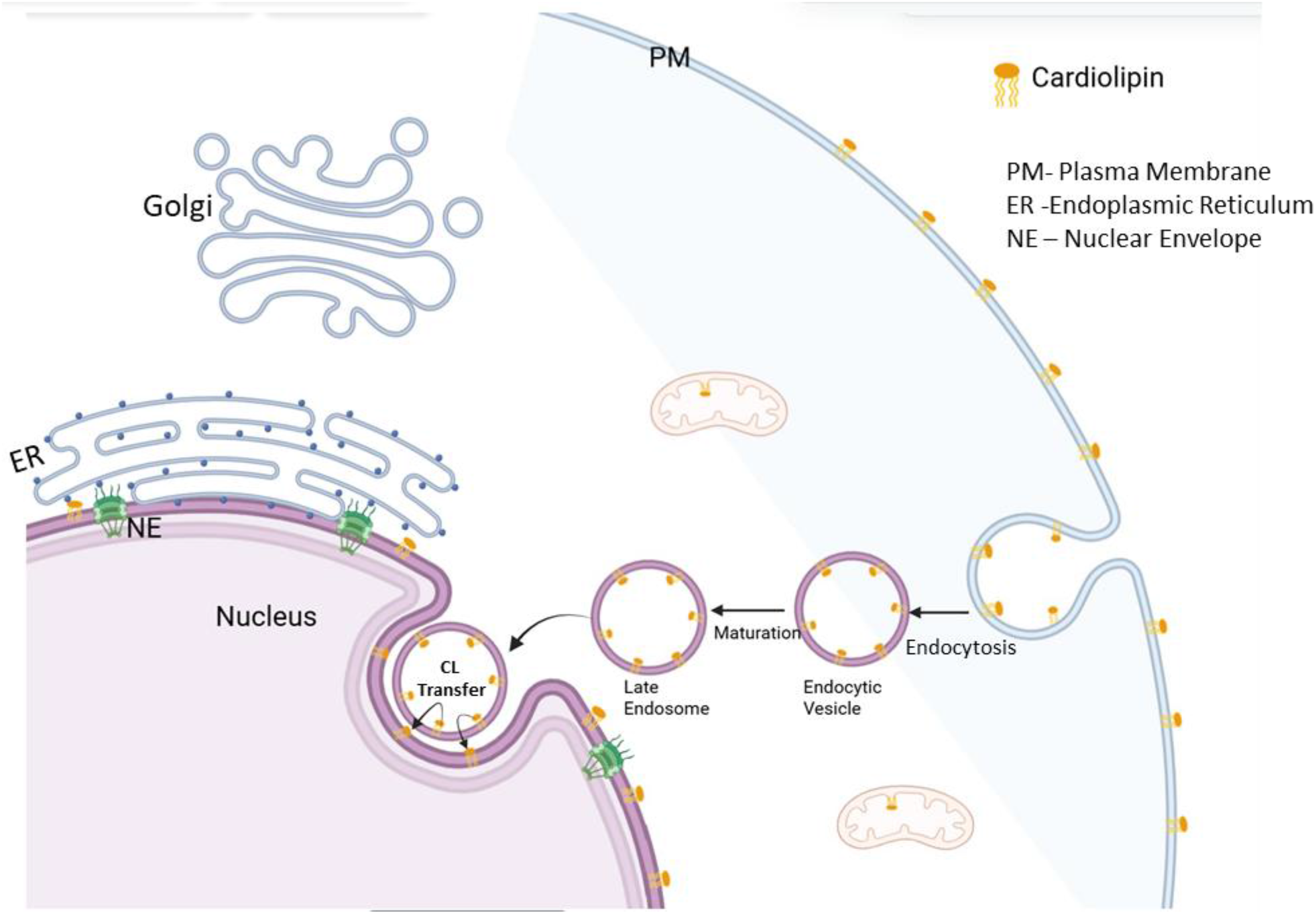
Model showing transfer of cardiolipin from the plasma membrane to the nuclear envelope. Cardiolipin present in the plasma membrane (PM) is internalized by endocytosis, passes through early endosome to late endosome and subsequently delivered to the nuclear envelope (NE) without membrane fusion. This novel endocytic route is important for rapid nuclear expansion.

## Notes

### Competing Interest Statement

The authors have declared no competing interest.

